# Assessing the influence of transcript enrichment methods on RNA-sequencing expression profiles

**DOI:** 10.64898/2026.12.03.769225

**Authors:** Maryke L. Grobler, Conner Robinson, Anusha Ravishankar, Seo Yeon Kim, Piet Rottinghuis, Ellen T. Kephart, A. Geoffrey Lyle, Anouk van den Bout, Olena M. Vaske, Holly C. Beale

## Abstract

**Background:** Bulk RNA-sequencing (RNA-seq) has been an invaluable tool for biomedical research. Two commonly used transcript enrichment methods utilized during RNA sequencing library construction are Poly(A)-selection (PolyA) and ribosomal RNA-depletion (RiboD). These methods target transcript populations that only partially overlap, and it is unclear to what extent data from these two approaches are comparable. The Treehouse Childhood Cancer Initiative has generated large harmonized tumor RNA-seq compendia, which are organized based on transcript enrichment methods. In this study, we evaluated the effects of PolyA and RiboD transcript enrichment methods on RNA-seq-measured gene expression and quantified the errors introduced when comparing datasets derived from libraries constructed using the different transcript enrichment methods. We analyzed the effects of transcript enrichment methods on dataset similarity, gene expression profiles, and differential expression analysis.

**Findings:** We found that RNA-seq datasets generated from libraries constructed using PolyA and RiboD generally detected different numbers of expressed genes within a disease, and varied in the measured expression values for a given gene. These different transcriptomic profiles returned conflicting differentially expressed gene results when comparing diseases across transcript enrichment methods.

**Conclusions:** Our study indicated that samples prepared with PolyA and RiboD transcript enrichment methods yield distinct transcriptomic profiles. Consequently, caution must be taken when performing comparative gene expression studies across transcript enrichment methods, and the usage of transcript enrichment methods must be well-documented and considered prior to comparative analysis.

## Background

RNA-sequencing (RNA-seq) has been revolutionary in the development of diagnostic and therapeutic tools in biomedical research. It has been used to disentangle transcriptional subtypes within a disease, as well as elucidate treatment options by comparing gene expression across diseases [1–7]. However, gene expression analyses for rare diseases, such as pediatric cancers [8,9], have often been limited by low sample availability and lack the statistical power needed for confident conclusions, severely restricting research outcomes [10]. Accordingly, combining rare disease datasets from multiple studies is crucial in progressing research and clinical outcomes. To help overcome this challenge, the Treehouse Childhood Cancer Initiative has compiled large harmonized RNA-seq datasets for pediatric cancers [10]. These compendia are organized based on the transcript enrichment method used during library preparation: for example, poly(A)-selection (PolyA) and ribosomal RNA-depletion (RiboD).

Since over 90% of the RNA in a cell are ribosomal RNAs (rRNAs) [11], studies of other RNA species must enrich for transcripts of interest, such as mRNA transcripts, during RNA-seq library preparations. PolyA and RiboD methods enrich different populations of RNA, and the choice of which method to use depends on the context of the application. PolyA libraries use oligo(dT) primers to positively enrich RNAs that contain a poly(A) tail, such as mRNA and some lncRNAs. Since PolyA library construction requires high quality input RNA, tissue samples preserved by flash freezing are often the best candidates. Conversely, RiboD libraries remove rRNAs through hybridization capture, digestion, and magnetic bead separation [11,12], leaving behind the rest of the transcriptome, such as mRNAs, lncRNAs, replicative histone RNAs, tRNAs, and other non-coding RNAs [13]. Since it does not require the presence of a polyA tail, this method is appropriate even when the input RNA is fragmented, such as from tissues preserved with FFPE. While attempts have been made to integrate data from these different library types, it is unclear how combining PolyA and RiboD datasets impact differential expression analyses [14,15].

In this study, we used the Treehouse PolyA and RiboD RNA-seq compendia [10] to analyze the effects of transcript enrichment methods on gene expression profiles in six tumor types, with the majority of datasets derived from pediatric, adolescent, and young adult patients: synovial sarcoma (SS), alveolar rhabdomyosarcoma (aRMS), Wilms tumor (WT), neuroblastoma (NB), acute lymphoblastic leukemia (ALL), and acute myeloid leukemia (AML). We studied whether the analysis of PolyA and RiboD datasets produced comparable results in terms of gene expression measurements, sample similarity, and differential expression analyses, as these are common applications of RNA-seq analyses. Within each of the six diseases we analyzed, our results showed that RiboD datasets captured a greater number of uniquely measurable genes than PolyA, and genes detected in PolyA datasets typically appeared to be more highly expressed than in RiboD datasets. This pattern of systematic shifts in expression measurements persisted in PolyA and RiboD datasets of high quality technical replicates from a single homogeneous sample source, suggesting that these differences are caused by the differences in library preparation. Additionally, comparing disease cohorts across transcript enrichment methods with differential expression analysis generated false positives and negatives relative to comparisons within either of the transcript enrichment methods. These erroneously detected genes were not consistent across tissues. Overall, our study highlighted the importance of documenting the transcript enrichment method used to generate RNA-seq datasets, as well as the limitations in performing comparative analyses across libraries from different transcript enrichment methods.

## Results

### Within diseases, transcript enrichment methods corresponded to systemic shifts in expression measurements in datasets from multiple sources

The vast majority of eukaryotic protein-coding genes undergo numerous co- and post-transcriptional modifications, including splicing, 5’-capping, and 3’ polyadenylation, which together produce a mature mRNA [16]. Poly(A) enrichment (PolyA) selects for RNAs with a polyA tail (polyA+ RNAs) by annealing with oligo(dT) primers. This results in an RNA-seq library that is expected to be composed of mRNAs and some long non-coding RNAs (lncRNA). Conversely, ribosomal RNA-depletion (RiboD) utilizes probes to specifically remove ribosomal RNA, leaving behind the rest of the transcriptome (polyA+ and polyA- RNAs). It has generally been accepted by people who are familiar with transcript enrichment methods that the RNA-seq libraries from these two methods cannot be merged or compared without transformation [12]. However, the impact of merging gene expression measurements from PolyA and RiboD datasets remains unclear.

To visualize gene expression differences between PolyA and RiboD datasets, we merged the Treehouse Childhood Cancer Initiative’s v25.01 Tumor RiboD and PolyA compendia [10] and performed dimensionality reduction by uniform manifold approximation and projection (UMAP). Since the PolyA compendium comprised 13,359 datasets across 136 diseases, and the RiboD compendium comprised 2,079 datasets across 129 diseases, we subsampled the PolyA compendium to match the number of datasets present in the RiboD compendium for each disease. We saw that datasets were generally projected into distinct areas according to their transcript enrichment method (Fig. 1A), even amongst datasets derived from the same disease (Fig. 1B). This led us to hypothesize that there are transcriptional differences between PolyA and RiboD datasets for a given disease, likely due to the non-overlapping transcripts measured between PolyA and RiboD datasets.

**Fig. 1.**
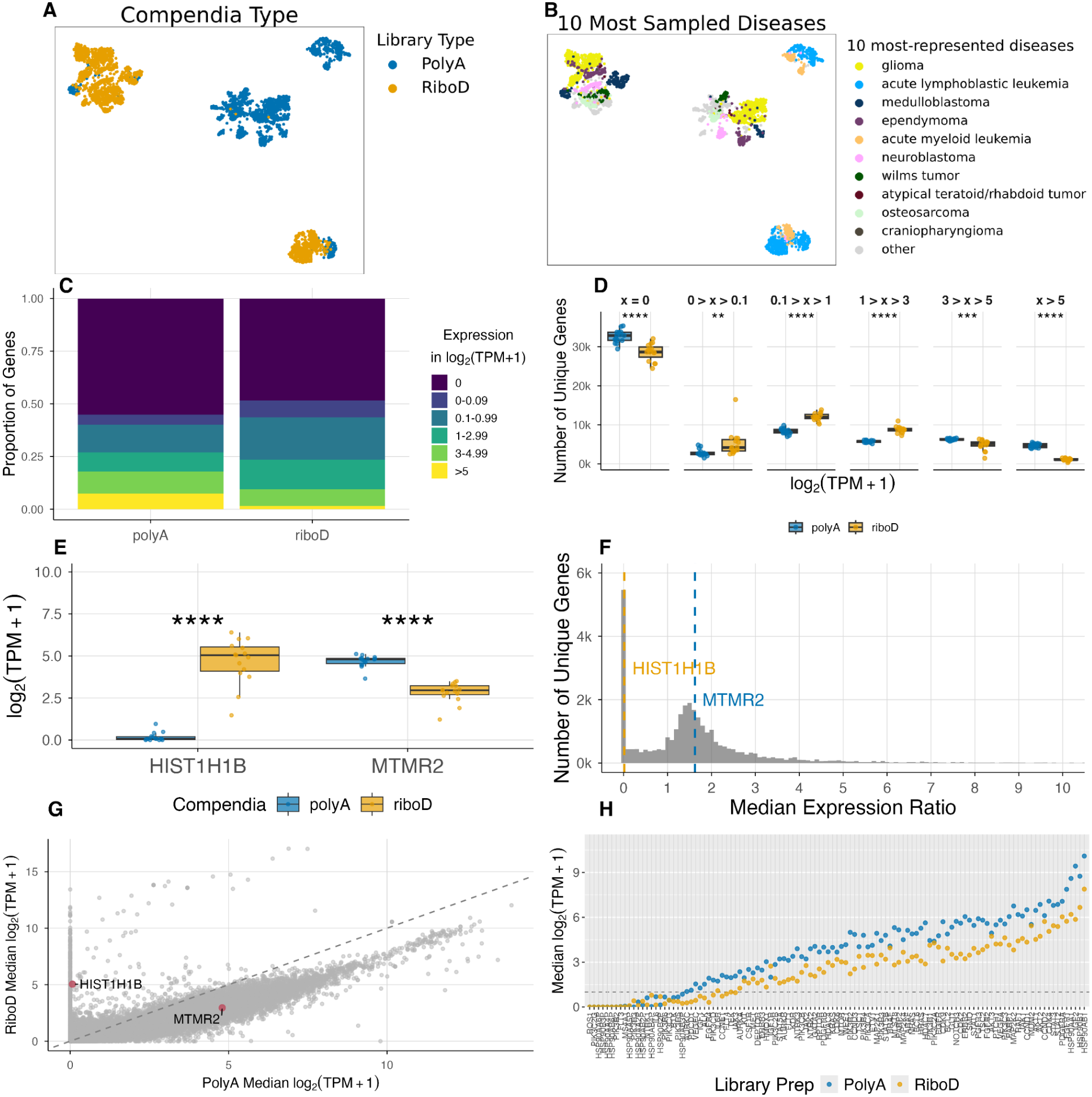
Gene expression profiles from RNA-seq libraries prepared using different transcript enrichment methods. **A)** Uniform Manifold Approximation and Projection (UMAP) of sample size-matched PolyA and RiboD compendia labeled by transcript enrichment method. **B)** UMAP of sample size-matched PolyA and RiboD compendia labeled by top 10 most represented diseases in each compendia. **C-H)** Data shown are for synovial sarcoma (n = 15 in PolyA; n = 15 in RiboD); data for other diseases are shown in supplemental figures and display a similar trend. **C)** The proportion of unique genes expressed at different log_2_(TPM+1) levels. **D)** The number of unique genes expressed at increasing log_2_(TPM+1) levels. **E)** (Left) Boxplot showing expression level of HIST1H1B (ENSG00000184357.4), a nonpolyadenylated histone subunit gene. (Right) Boxplot showing expression of MTMR2 (ENSG00000087053.18), a representative polyadenylated gene. **F)** Histogram of median ratio distributions. **G)** Scatterplot showing median expression per gene. **H)** Median expression of selected druggable genes. For parametric data, significance was determined using a T-test (Welch’s t-test for data with unequal variance); for non-parametric data, significance was determined using a Mann Whitney U test. Significance level: p<0.05 = *, p<0.01 = **, p<0.001 = ***, p<0.0001 = ****.

We then further investigated 6 distinct diseases: synovial sarcoma (SS), alveolar rhabdomyosarcoma (aRMS), Wilms tumor (WT), neuroblastoma (NB), acute myeloid leukemia (AML), and acute lymphoblastic leukemia (ALL). To minimize the impact of biological sample variability between PolyA and RiboD datasets within a disease, we performed Spearman correlation analysis based on the disease and transcript enrichment method. Since each disease had different numbers of datasets in each compendium, we subsampled each disease to include datasets with the highest median correlation score for a given transcript enrichment method, with equal numbers of datasets between PolyA and RiboD (Fig. S1). SS, aRMS, WT, and NB each had n=15 for PolyA and n=15 for RiboD; ALL and AML each had n=20 for PolyA and n=20 for RiboD. We carried out all downstream analyses focusing on these most highly correlated datasets within a disease and transcript enrichment method. Sample information such as age, sex, and source can be found in Additional File 1. For the sake of brevity, the figures for aRMS, WT, NB, AML, and ALL results are in Supplementary Figures S2-S7.

Since RiboD datasets were expected to contain both polyadenylated and non-polyadenylated transcripts, whereas PolyA datasets were expected to only contain polyadenylated transcripts, we hypothesized that the measured expression in each library type will be impacted. Since the method of calculating expression in transcripts per million (TPM) required that all TPM values sum to one million in a dataset, an increase in the number of measured transcripts would change the allocation of TPM values rather than the total TPM values. We analyzed the proportion (Fig. 1C and Fig. S2) and number (Fig. 1D and Fig. S3) of unique genes measured at increasing log_2_(TPM+1) expression levels. We saw that while the proportion of genes at a moderate expression level (i.e., log_2_(TPM+1) = 1-2.99, 3-4.99) were higher in RiboD datasets for a given disease, the PolyA datasets had a higher number of genes measured at high (i.e. log_2_(TPM+1) > 5) expression levels. This supported the hypothesis that RiboD libraries measured more unique genes, and the overall expression level per gene was lower in RiboD than in PolyA libraries. The median number of unique genes per expression level for each disease are summarized in Table 1.

**Table 1.** Median number of genes per expression level in each disease and transcript enrichment method.

|  | **Median log<sub>2</sub>(TPM+1)** |  |  |  |  |  |
| **Disease_compendia** | **0** | **0-0.09** | **0.1-0.99** | **1-2.99** | **3-4.99** | **>5** |
|---|---|---|---|---|---|---|
| **ALL_PolyA** | 33,038 | 1,841 | 8,796 | 5,788 | 5,470 | 5,092 |
| **ALL_RiboD** | 30,443 | 7,821 | 10,765 | 7,769 | 2,955 | 787 |
| **AML_PolyA** | 31,259 | 1,846 | 9,167 | 7,220 | 6,057 | 4,792 |
| **AML_RiboD** | 30,389 | 6,941 | 10,608 | 7,974 | 3,963 | 962 |
| **NB_PolyA** | 29,242 | 3,859 | 9,459 | 6,633 | 6,271 | 4,900 |
| **NB_RiboD** | 24,377 | 7,644 | 13,828 | 9,698 | 4,419 | 780 |
| **SS_PolyA** | 32,896 | 2,601 | 8,400 | 5,754 | 6,212 | 4,701 |
| **SS_RiboD** | 28,656 | 4,169 | 11,974 | 8,811 | 5,182 | 1,056 |
| **WT_PolyA** | 30,520 | 4,333 | 9,562 | 5,731 | 6,006 | 4,426 |
| **WT_RiboD** | 26,529 | 6,867 | 13,426 | 8,865 | 4,122 | 859 |
| **aRMS_PolyA** | 28,815 | 5,071 | 9,714 | 6,638 | 6,268 | 4,046 |
| **aRMS_RiboD** | 27,295 | 5,693 | 12,768 | 9,376 | 4,060 | 876 |

To further illustrate the differences in gene expression between datasets from different transcript enrichment methods, we compared the measured expression levels of a representative non-polyadenylated and polyadenylated gene in PolyA and RiboD datasets (Fig. 1E, left and right, respectively, and Fig. S4). To identify a representative polyadenylated gene, we first found the median PolyA:RiboD ratio of expression for each gene in a given disease, calculated as the median expression in PolyA datasets divided by the median expression in RiboD datasets. We then found the gene with a median expression ratio closest to the median of the median expression ratios across all genes. This median ratio gene represented the average relative difference between measured expression in PolyA and RiboD for a polyadenylated gene (Fig. 1E, right, and Fig. S4). Since non-polyadenylated genes were expected to be measured in RiboD datasets and not PolyA datasets, we visualized HIST1H1B, a member of the histone H1 family known to be non-polyadenylated [13,17]. As expected, we measured consistently lower levels of HIST1H1B across PolyA datasets, while RiboD datasets showed moderate to high levels (Fig. 1E, left, and Fig. S4). Since HIST1H1B is not always zero here or in other datasets, we can conclude that PolyA selection is not a perfect process or HIST1H1B is sometimes polyadenylated. This may also be the case for genes with zero to low expression measurements in other PolyA datasets and higher expression measurements in RiboD datasets within a disease.

Figures 1F and S5 show the distributions of median ratios across all measurable genes in PolyA and RiboD datasets, excluding those with a median of zero in RiboD datasets. In SS datasets, the gene with the median of those ratios was MTMR2, with a median ratio expression of 1.62. Since most ratios were above 1, most genes measurable in both PolyA and RiboD libraries appeared to have higher expression in PolyA datasets.

We continued to demonstrate the transcriptional differences between PolyA and RiboD datasets by plotting the median log_2_(TPM+1) level of each gene (Fig. 1G and Fig. S6). We saw the majority of genes had moderate to high measurable expression levels in PolyA datasets with lower measurable expression in RiboD datasets. We also found that there was a group of genes with high expression in RiboD datasets and low or zero expression in PolyA datasets, which we hypothesized to represent either nonpolyadenylated genes or genes that undergo high deadenylation. Furthermore, we saw the effect of transcript enrichment methods on expression measurements of selected druggable genes [3] to be consistent with the other findings; here too the median measured expression in PolyA datasets was higher than the median measured expression in RiboD datasets for a given disease (Fig. 1H and Fig. S7). Since the HugoIDs of some genes mapped to multiple EnsemblIDs, we plotted the druggable genes based on EnsemblIDs while labelling them based on HugoIDs for readability. The median expression for druggable genes, including HugoIDs and EnsemblIDs, can be found in Additional File 2. Taken together, these findings provided evidence that the impact of transcript enrichment methods changed global gene expression profiles as well as expression measurements of specific genes that are of interest in clinical and research applications.

### Within a single RNA isolate, transcript enrichment methods corresponded to systemic shifts in expression measurements

Since we observed systematic differences in measured gene expression when comparing heterogeneous, multi-source datasets, we were interested in knowing if these patterns persist in homogeneous datasets from high quality technical replicates. We performed RNA-sequencing of libraries constructed using polyA-selection (PolyA) and rRNA-depletion (RiboD) from the same RNA isolate of a pediatric cancer cell line, SU-DIPG-IV (diffuse intrinsic pontine glioma IV) [18]. Expression was quantified using the same pipeline that generated the compendia datasets in Fig. 1.

To determine whether the use of transcript enrichment method affected dataset similarity, we performed Spearman correlation analysis after first removing genes with low expression and then removing genes with low variability. We defined lowly expressed genes as those with an expression of 0 in at least 80% of samples; low-variability genes are the 20% of genes with the lowest standard deviation across all samples. We observed that datasets from libraries generated with the same transcript enrichment method were more highly correlated than datasets from libraries generated with different transcript enrichment methods (Fig. 2A). The consequences of transcript enrichment method selection that we saw in the heterogeneous, multi-source datasets (Fig. 1) were also present in these data. RiboD libraries measured more unique genes than PolyA, while PolyA datasets had a higher proportion (Fig. 2B) and number (Fig. 2C) of genes measured at high expression levels (i.e. log2(TPM+1) > 5). We again observed lower measured expression of the representative nonpolyadenylated gene HIST1H1B in the PolyA datasets, while the measured expression of the representative polyadenylated gene NUDT5 was shifted higher in PolyA relative to RiboD datasets (Fig. 2D). To determine the average relative distance in measured expression between PolyA and RiboD datasets, we calculated the median expression ratio for each gene as the median PolyA expression divided by the median RiboD expression. We saw the distribution of median ratios peak above 1 with the average median ratio of 1.34, which indicated that the shift in measured expression was predominantly due to the mathematical calculation of TPM, rather than biological variability (Fig. 2E). We saw this shift in measured expression again by plotting the median expression in PolyA against the median expression in RiboD, where most genes had higher measured expression in PolyA than in RiboD datasets (Fig. 2F). We also highlighted this effect amongst selected clinically relevant druggable genes [3] (Fig. 2G). Overall, the differences in expression measurements persisted in a highly controlled technical replicate study, where each dataset was derived from a single RNA isolate and uniformly processed by a single technician and sequenced in the same sequencer run.

**Fig. 2.**
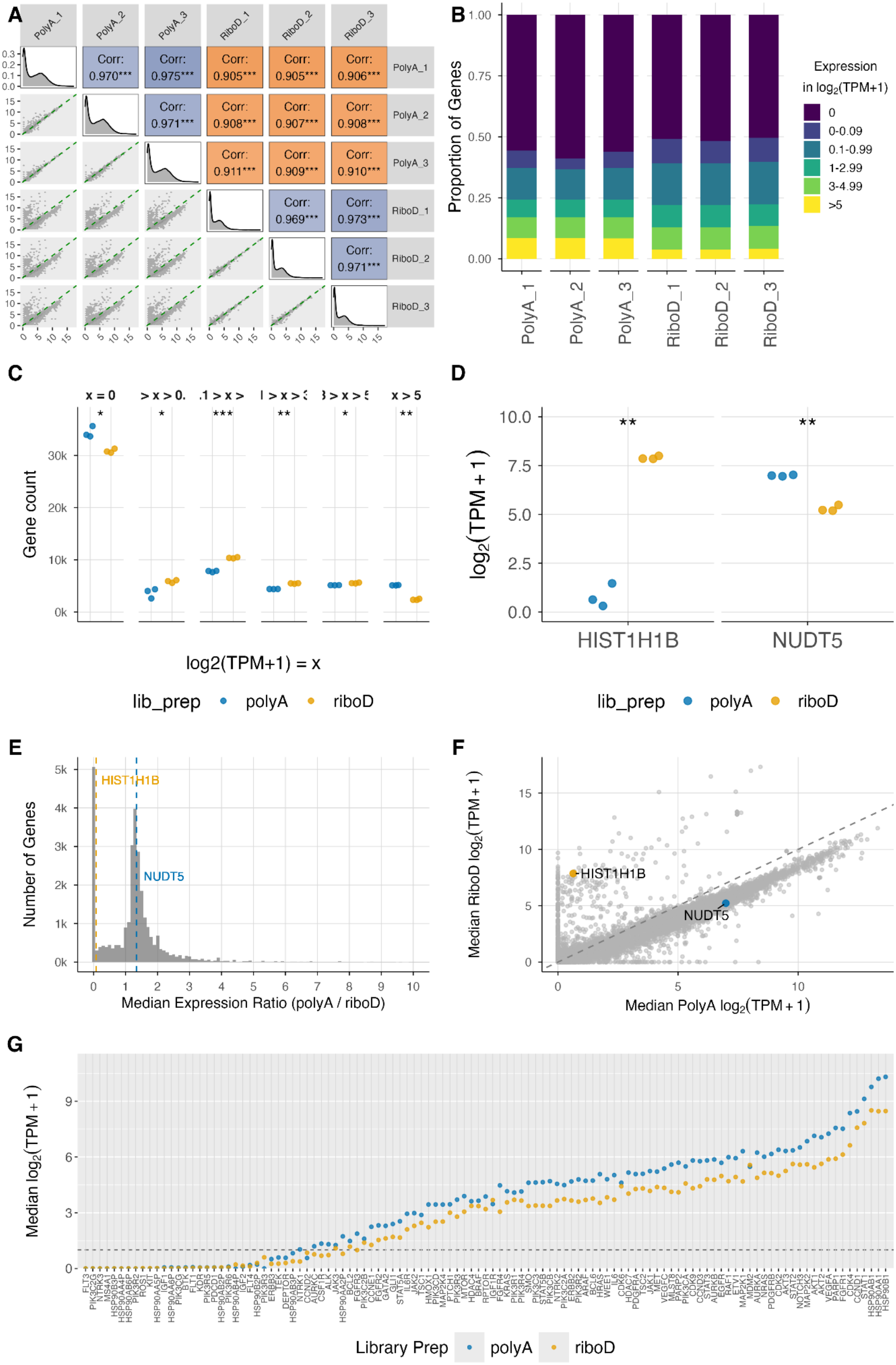
Gene expression profiles from PolyA and RiboD technical replicates derived from a single RNA isolate. **A)** (Top-right) Spearman correlation scores comparing PolyA and RiboD datasets. (Diagonal) Density of gene expression values for genes measured within each dataset. (Bottom-left) Comparisons of expression values of each gene between each pair of samples, where the y-axis reflects expression in the right dataset and the x-axis reflects expression in the top dataset. **B)** The proportion of unique genes expressed at different log_2_(TPM+1) levels. **C)** The number of unique genes expressed at increasing log_2_(TPM+1) levels. **D)** (Left) Expression of HIST1H1B (ENSG00000184357.4), a nonpolyadenylated histone subunit gene. (Right) Expression of NUDT5 (ENSG00000165609.12), a representative polyadenylated gene. **E)** Median ratio distributions for all genes, excluding those with a median of zero in RiboD datasets. **F)** Comparison of median expression in PolyA and RiboD datasets for all genes. **G)** Median expression of selected druggable genes. Student’s t-test; significance level: p<0.05 = *, p<0.01 = **, p<0.001 = ***.

### Differential expression analysis revealed biased numbers of statistically significant genes when comparing across disease and transcript enrichment methods

Next, we investigated how global gene expression differences influence differential expression analysis. To demonstrate a typical differential expression experiment, we compared expression in similar diseases using datasets generated from the same transcript enrichment method. We then assessed potential bias by repeating the experiment comparing datasets generated from different transcript enrichment methods. We compared gene expression profiles of similar diseases: synovial sarcoma (SS) relative to alveolar rhabdomyosarcoma (aRMS), Wilms tumor (WT) relative to neuroblastoma (NB), and acute lymphoblastic leukemia (ALL) relative to acute myeloid leukemia (AML). For the sake of brevity, aRMS-SS is the representative analysis shown in Figure 3, while NB-WT and ALL-AML results are in Supplementary Figures S8-S11.

**Fig. 3.**
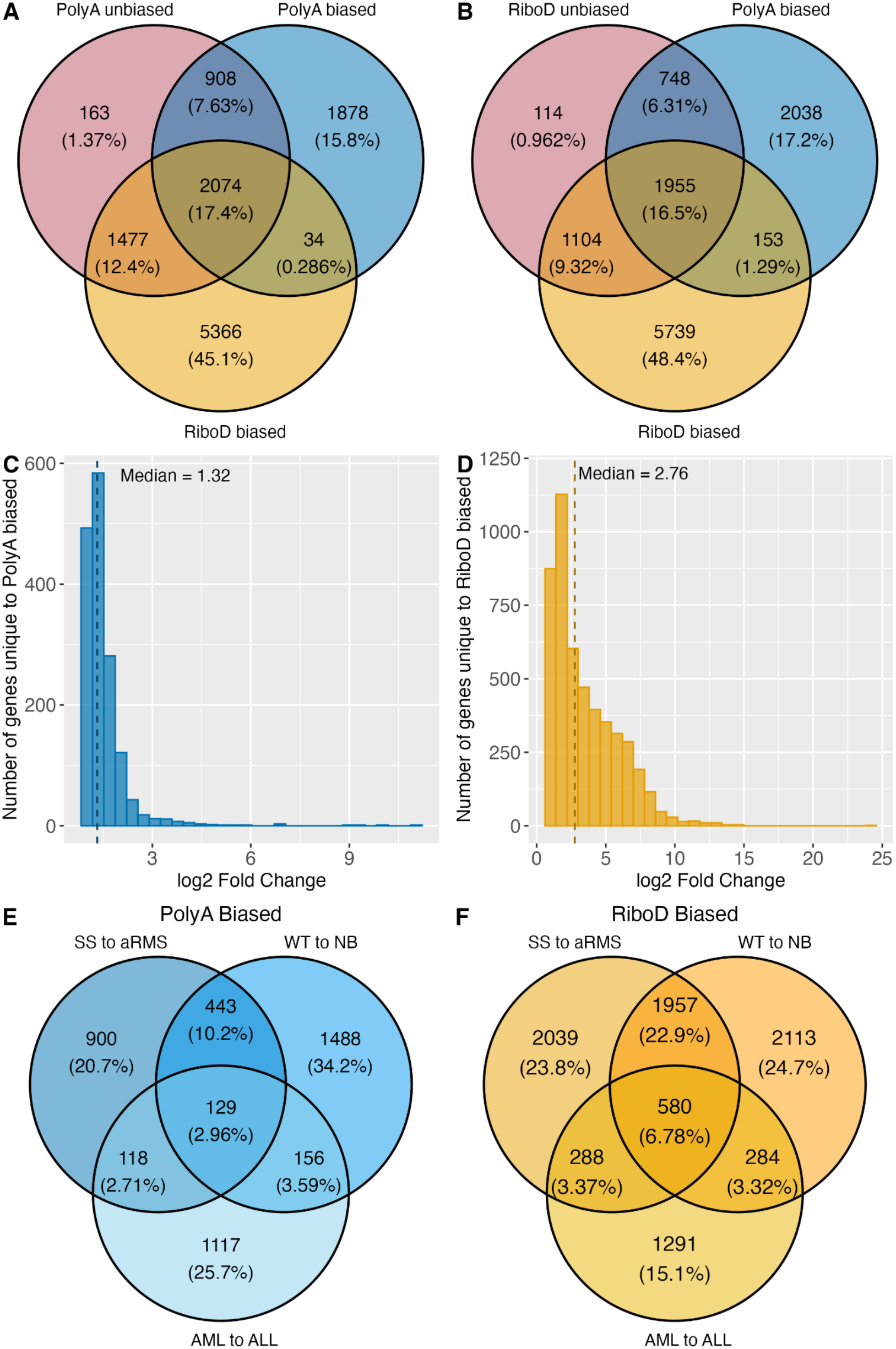
Assessment of biases in differential expression analysis when comparing across transcript enrichment methods. **A, B)** Intersections of genes found to be upregulated in SS relative to aRMS when comparing either PolyA to PolyA (top left, section A) or RiboD to RiboD (top left, section B) to findings from PolyA relative to RiboD (top right, PolyA-biased), and RiboD relative to PolyA (bottom, RiboD-biased). **C)** Distribution of log_2_ fold change values of genes with significantly increased expression measurements in the comparison of SS PolyA to aRMS RiboD and no other SS-aRMS comparisons. **D)** Distribution of log_2_ fold change values of genes with significantly increased expression measurements uniquely in the comparison of SS RiboD relative to aRMS PolyA and no other SS-aRMS comparisons. **E)** Intersections of genes with significantly increased expression measurements in comparisons of PolyA relative to RiboD: SS relative to aRMS, WT relative to NB, and AML relative to ALL. **F)** Intersections of genes with significantly increased expression measurements in comparisons of RiboD relative to PolyA: SS relative to aRMS, WT relative to NB, and AML relative to ALL. (SS = synovial sarcoma, aRMS = alveolar rhabdomyosarcoma, WT = Wilms tumor, NB = neuroblastoma, AML = acute myeloid leukemia, ALL = acute lymphoblastic leukemia). Threshold of significance: log_2_FC>1; padj<0.05.

To identify biologically relevant differentially expressed genes between SS and aRMS, we compared RiboD to RiboD (RiboD-unbiased control) and PolyA to PolyA (PolyA-unbiased control). To assess genes that appear differentially expressed due to the transcript enrichment method, we compared PolyA to RiboD and RiboD to PolyA. We hypothesized that the genes with significantly increased expression measurements in PolyA relative to RiboD would be biased towards marginally significant polyadenylated genes, due to the PolyA samples having fewer number of detectable genes than the RiboD samples. Thus, we called this group “PolyA-biased”. Conversely, we reasoned that the genes with significantly increased expression measurements in RiboD relative to PolyA would be biased toward nonpolyadenylated genes, due to the absence of nonpolyadenylated genes in the PolyA samples. We called this group “RiboD-biased”.

To determine the extent to which transcript enrichment methods impact differential expression results, we compared genes with significantly increased expression measurements between PolyA-unbiased, PolyA-biased, and RiboD-biased analyses (Fig. 3A and Fig. S8) and between RiboD-unbiased, PolyA-biased, and RiboD-biased analyses (Fig. 3B and Fig. S9). In the control conditions, we identified 3,921 (RiboD-unbiased control) and 4,622 (PolyA-unbiased control) genes with significantly increased expression measurements. In the biased conditions, we identified 8,951 (RiboD-biased) and 4,894 (PolyA-biased) genes with significantly increased expression measurements. When considering all 12,012 genes with significantly increased expression measurements detected in any of the four SS-aRMS comparisons (PolyA-unbiased, RiboD-unbiased, PolyA-biased, and RiboD-biased), 13.2% of genes (n = 1590) were unique to PolyA-biased, while 40.5% of genes (n = 4864) were unique to RiboD-biased. For WT relative to NB, we found that 15.9% of genes with significantly increased expression measurements were unique to PolyA-biased, while 35.3% of genes were unique to RiboD-biased. For AML relative to ALL, we found that 14.3% of genes with significantly increased expression measurements were unique to PolyA-biased, while 22.9% of genes were unique to RiboD-biased. The total numbers of differentially expressed genes in the unbiased controls and biased comparisons, as well as the number of differentially expressed genes unique to each comparison, are summarized in Table 2.

**Table 2.** The number of total and uniquely differentially expressed genes per disease comparison.

|  |  | **Total** | **PolyA unbiased total (unique)** | **RiboD unbiased total (unique)** | **PolyA biased total (unique)** | **RiboD biased total (unique)** |
|---|---|---|---|---|---|---|
| SS-aRMS | up | **12,012** | 4,622 (161, 1.3%) | 3,921 (112, 0.9%) | 4,894 (1,590, 13.2%) | 8,951 (4,864, 40.5%) |
|  | down | **13,664** | 6,759 (222, 1.6%) | 4,981 (55, 0.4%) | 10,438 (4,102, 30%) | 5,711 (1,712, 12.5%) |
| WT-NB | up | **13,981** | 5,557 (194, 1.4%) | 4,144 (150, 1.1%) | 5,907 (2,216, 15.9%) | 9,793 (4,934, 35.3%) |
|  | down | **15,370** | 7,876 (421, 2.7%) | 6,065 (163, 1.1%) | 11,990 (4,553, 29.6%) | 6,127 (1,361, 8.9%) |
| AML-ALL | up | **10,652** | 5,586 (277, 2.6%) | 3,599 (124, 1.2%) | 5,140 (1,520, 14.3%) | 7,252 (2,443, 22.9%) |
|  | down | **9,173** | 3,878 (276, 3.0%) | 3,116 (153, 1.7%) | 6,346 (2,988, 32.6%) | 4,115 (1,274, 13.9%) |

We then sought to determine whether the genes with significantly increased expression measurements in PolyA-biased had a similar log_2_ fold change as the genes with significantly increased expression measurements in RiboD-biased. From the four comparisons (PolyA-unbiased, RiboD-unbiased, PolyA-biased, and RiboD-biased), we took the genes with significantly increased expression measurements only in the PolyA-biased SS-aRMS comparison and none of the other three comparisons, and visualized the number of genes across log_2_ fold change values (Fig. 3C, Fig. S10). For SS relative to aRMS, we found that these genes had a median log_2_ fold change value of 1.32. For NB relative to WT, we found the median to be 1.43; for AML relative to ALL we found the median to be 1.34. We saw that the upregulated genes unique to the RiboD-biased comparison displayed a wider distribution of log_2_ fold change values, with the median log_2_ fold change of 2.76 for SS relative to aRMS (Fig. 3D). For WT relative to NB, the median was 2.60; for AML relative to ALL, the median was 1.75 (Table 3, Fig. S11). The small shift we see in the PolyA-biased results is consistent with an increase due to fewer genes detected, while the larger shift we see in RiboD-biased results is consistent with genes being barely detected in the PolyA data. This indicated that while there were true biologically upregulated genes in each disease comparison, there were a considerable number of genes that were found to be statistically significant as an artifact of the transcript enrichment method. Our finding suggested the bias in gene expression was not exclusive to specific diseases, such SS and aRMS, but rather a result of how transcripts were enriched during RNA-sequencing library construction.

**Table 3.** The median log_2_ fold change values for uniquely differentially expressed genes in the biased comparisons.

|  |  | **Unique to PolyA biased** | **Unique to RiboD biased** |
|---|---|---|---|
| SS-aRMS | up | 1.32 | 2.76 |
|  | down | -2.9 | -1.36 |
| WT-NB | up | 1.43 | 2.60 |
|  | down | -3.1 | -1.33 |
| AML-ALL | up | 1.34 | 1.75 |
|  | down | -1.62 | -1.30 |

We found a complementary trend in the numbers of genes with significantly decreased expression measurements across these comparisons (Table 2, Fig S13). In each case, more genes had significantly reduced expression in the PolyA-biased condition than in the RiboD-biased condition. This likely reflects the large number of non-polyadenylated genes that are not enriched by PolyA selection and thus appear to have lower expression in the PolyA-biased condition. We also observed an inverse relationship in the median log_2_ fold change values in genes with significantly decreased expression measurements in the PolyA-biased and RiboD-biased comparisons (Table 3, Fig S14-S15).

Although each disease had a specific gene expression profile, we were interested in knowing whether the genes with significantly increased expression measurements in either PolyA-biased or RiboD-biased comparisons had any commonality among the different diseases. We compared the genes uniquely found in PolyA-biased (Fig. 3E) and RiboD-biased (Fig. 3F) across each disease comparison. We saw sizable overlap in genes between the solid tumor types (10.2% for PolyA-biased between SS-aRMS and WT-NB; 23.3% for RiboD-biased between SS-aRMS and WT-NB), but there were few genes in common amongst all disease comparisons (3.0% for PolyA-biased, 6.3% for-RiboD biased). We saw similar trends for genes with significantly decreased expression measurements (Fig. S16-S17). We found that although there was a considerable number of genes unique to PolyA-biased or RiboD-biased in each disease comparison, the identity of these genes were substantially different across the disease comparisons we included and we could not draw generalizations about which genes would be consistently affected across diseases.

## Discussion

In this study, we analyzed the effects of transcript enrichment methods, specifically ribosomal RNA-depletion (RiboD) and poly(A)-enrichment (PolyA), on RNA-sequencing datasets of various tumor types. First, we analyzed gene expression patterns in publicly available datasets. These data were diverse in both sample origin (i.e. derived from various individuals) and sample handling (i.e. processed by various technicians at multiple institutions). Although we observed systematic differences in measured gene expression consistent with transcript enrichment across these heterogeneous datasets, we wanted to confirm that they could be attributed to the choice of transcript enrichment method rather than confounding variables. To do this, we generated technical replicates of PolyA and RiboD datasets that removed major potential confounding factors, since they were derived from a single RNA isolate extracted from cell line SU-DIPG-IV, processed by a single technician, and sequenced on the same instrument.

Our findings revealed systematic differences between PolyA and RiboD datasets in both the number of measurable genes and their expression values (Fig 1 and Fig 2). The presence of these differences in both the multi-source datasets and the technical replicates indicated that these inconsistencies were due to the difference in transcript enrichment method. We found that these differences affected gene expression similarity and differential expression analysis (Fig 1-3). We also found that while the number of genes with discrepancies in expression measurements and differential expression between PolyA and RiboD datasets were similar across diseases, the identity of these genes were different in each disease (Fig 3E-F).

In order to reduce technical variability and batch effects (i.e. differences that arise from combining datasets from different sources), RNA-sequencing libraries need to be normalized. One common approach is to normalize by gene length and sequencing depth [19], such as to transcripts per million (TPM). This equalizes the overall library size between samples, allowing for cross-sample comparisons. However, RiboD libraries detect more genes overall than PolyA, causing abundance of polyadenylated transcripts to appear lower in a RiboD library than in a PolyA library even when expression is identical in the RNA input. The inconsistency between transcript enrichment methods creates false positives and false negatives when gene expression measurements from RiboD and PolyA samples are compared.

A typical use case for comparative analysis is to determine whether a gene of interest is differentially expressed between two tissues. For example, SOX14 is a transcription factor found to promote neuronal differentiation in chick embryos [20] and p53 signaling in cervical carcinoma cells [21]. We found SOX14 to be upregulated in SS relative to aRMS, but only when the comparison was made in PolyA samples. This gene was not found to be differentially expressed when the comparison was made between PolyA and RiboD samples, highlighting the importance of having access to and making use of accurate transcript enrichment metadata in research or clinical studies.

Having shown that the expression measurements derived from PolyA and RiboD datasets have considerable differences, this leads us to consider approaches that attempt mathematical corrections. Bush et al 2017 describes a method for integrating PolyA and RiboD datasets by mathematically correcting TPM differences between PolyA and RiboD datasets [15]. This method filters the reference transcriptome to include only expressed isoforms in the samples of interest, followed by a ratio-based mathematical correction on all transcripts measured in both PolyA and RiboD samples [15]. These corrections improve sample-level similarity among libraries prepared from the same transcript enrichment method, albeit this may be at the cost of removing underlying biological signals [14]. Nonetheless, there may be potential to reconcile targetable gene expression measurements for transcriptionally similar diseases or disease subtypes. Our study describes the extent to which PolyA and RiboD datasets differ in measured gene expression and the resulting impacts on differential expression analysis, thus detailing the challenges that have yet to be overcome with integrating PolyA and RiboD datasets.

Rare diseases, such as pediatric cancers, depend on data aggregation to advance life-saving research, and combining data for pediatric cancer research is crucial. However, care needs to be taken when comparing data from PolyA and RiboD libraries. In this study, we described the effects of comparative analysis across PolyA and RiboD datasets and demonstrated the need for large publicly available gene expression compendia with accurate metadata. We generated a reproducible framework for analyzing gene expression discrepancies between datasets, which will support future normalization strategies to integrate RiboD and PolyA data.

## Methods

### Data Description

For DESeq2 analyses, we downloaded the Treehouse Tumor Compendium v25.01 PolyA and Treehouse Tumor Compendium 25.01 Ribodeplete datasets from the UCSC Xena Browser [22] as Expected Counts with EnsemblID gene identifiers. For descriptive statistical analyses, Tumor PolyA and Tumor RiboD expression matrices were downloaded as log_2_(TPM+1) normalized expression data with Ensembl gene identifiers. To identify transcriptionally similar samples within a disease and transcript enrichment method, we performed Spearman correlation using the R package corrr (version 0.4.5). To equalize the number of samples in each disease, we selected samples from each disease/enrichment method based on the highest median correlation to the rest of the group. 100% of ALL RiboD, AML PolyA, AML RiboD, NB PolyA, SS PolyA, and WT PolyA were from fresh frozen tissue samples. Out of the 15 aRMS RiboD samples analyzed, 6 were from formalin-fixed paraffin-embedded (FFPE) tissues and 9 were from fresh frozen tissues. Out of 15 NB RiboD samples, 3 were from FFPE tissues and 12 were from fresh frozen tissues. Out of 15 WT RiboD samples, 1 was from FFPE tissue and 14 were from fresh frozen tissues. Out of 15 SS RiboD samples, 1 was from FFPE tissue, 3 were from fresh frozen tissues, and 11 had no information on tissue preservation methods. The ALL PolyA and aRMS PolyA samples had unknown tissue preservation methods. Additional information for each sample can be found in Additional File 1.

### SU-DIPG-IV Data Generation

Total RNA was extracted from an in-house cultured SU-DIPG-IV cell line [18] using the Quick DNA/RNA Miniprep Kit (Zymo Research). RNA concentration and quality (RINe) were assessed with the TapeStation RNA ScreenTape Assay (Agilent). Illumina sequencing libraries (PolyA and RiboD) were constructed in triplicate per preparation method, using the Illumina Stranded mRNA Prep and Illumina Stranded Total RNA Prep with Ribo-Zero Plus, respectively. Each of the six libraries was prepared with 500 ng of high-quality input RNA (RINe = 10).

Fragment size distribution was evaluated using the TapeStation D1000 Assay (Agilent). All six libraries were pooled in equimolar ratios and sequenced paired end on an Illumina NextSeq 550 instrument using the NextSeq 500/550 High Output Kit v2.5 (150 Cycles). Gene expression for each sample was quantified using the dockerized TOIL RNA-Seq pipeline [23,24]. The pipeline aligned reads to the human reference genome GRCh38 with human gene models GENCODE 23 using STAR (version 2.3.2a24) and quantified expression using RSEM (version 1.2.2523). Quality was assessed using the Treehouse MEND pipeline [25]. Data can be found on GEO under accession number GSE355383.

### UMAP Generation

Treehouse Tumor Compendium 25.01 PolyA and Treehouse Tumor Compendium 25.01 Ribodeplete datasets were downloaded as log_2_(TPM+1) normalized expression data with HugoID gene identifiers. The PolyA and RiboD compendia were randomly subsampled to contain equal numbers of datasets per disease for each transcript enrichment method. A nearest neighbor graph and two-dimensional UMAP embedding were generated using Scanpy (version 1.11.4) with default parameters. A fixed random seed was used to ensure reproducibility.

### Data Analysis and Figure Generation

Treehouse RNA-seq datasets were used as either log_2_(TPM+1) normalized expression (for descriptive analyses) or as estimated counts (for differential gene expression) with EnsemblID gene identifiers. Plots were made in R (version 4.5.2) using ggplot2 (version 4.0.0), tidyverse (version 2.0.0), VennDiagram (version 1.8.2), cowplot (version 1.2.0) patchwork (version 1.3.2), corrr (version 0.4.5), and GGally (version 2.4.0). Statistical analyses were performed in R 4.5.2. Unless otherwise noted, normality of data was determined using the Shapiro-Wilk test and equality of variance was analysed using an F-test. For parametric data, significance was determined using a T-test (Welch’s t-test for data with unequal variance); for non-parametric data, significance was determined using a Mann Whitney U test. The representative polyadenylated gene (Fig. 1E, Fig. 2D, Fig. S4) for each disease was found by calculating the median expression level in PolyA samples divided by the median expression level in RiboD samples.

### Differential Expression Analysis

Differential expression analysis was performed after filtering out lowly expressed genes (genes with an estimated count <10 in at least half of the samples of the comparative groups) using the R package DESeq2 (version 1.50.2), with significance threshold of an adjusted P-value < 0.05 and an absolute log_2_ fold change (log_2_FC) > 1.

## Code Availability

All scripts used for data processing and analysis are available in public Github repositories: https://github.com/UCSC-Treehouse/lib-prep-visualization for the generation of UMAPs in Figure 1; and https://github.com/UCSC-Treehouse/transcript_enrichment_bias_assessment for all other analyses.

## Acknowledgements

We thank the many researchers who shared their sequence data, as well as the children and adults who consented to donate their data to advance cancer research. We thank Michelle Monje and the McKenna Claire Foundation for supporting the generation of the SU-DIPG-IV cell line.

## Author Information

### Contributions

Data generation: A.V.D.B

Data access and processing: M.G., A.G.L., E.T.K., and H.C.B.

Data analysis: M.G., C.R., A.R., S.Y.K., P.R., and H.C.B.

Manuscript authorship and review: M.G., C.R., A.G.L., A.R., E.T.K., S.Y.K., P.R., A.V.D.B., O.M.V., and H.C.B.

Funding and scientific oversight: M.G., A.V.D.B., O.M.V., and H.C.B.

**Corresponding authors:** O.M.V.

## Ethics

This work involves analysis of previously released RNA-seq data and does not constitute human subject research according to the UCSC Institutional Review Board (IRB).

## Abbreviations

ALL: acute lymphoblastic leukemia
AML: acute myeloid leukemia
aRMS: alveolar rhabdomyosarcoma
NB: neuroblastoma
PolyA: poly(A)-selection
RiboD: ribosomal RNA-depletion
RNA-Seq: RNA sequencing
SS: synovial sarcoma
WT: Wilms tumor.

