## Supplemental Figure 17 for "Assessing the influence of transcript enrichment methods on RNA-sequencing expression profiles"

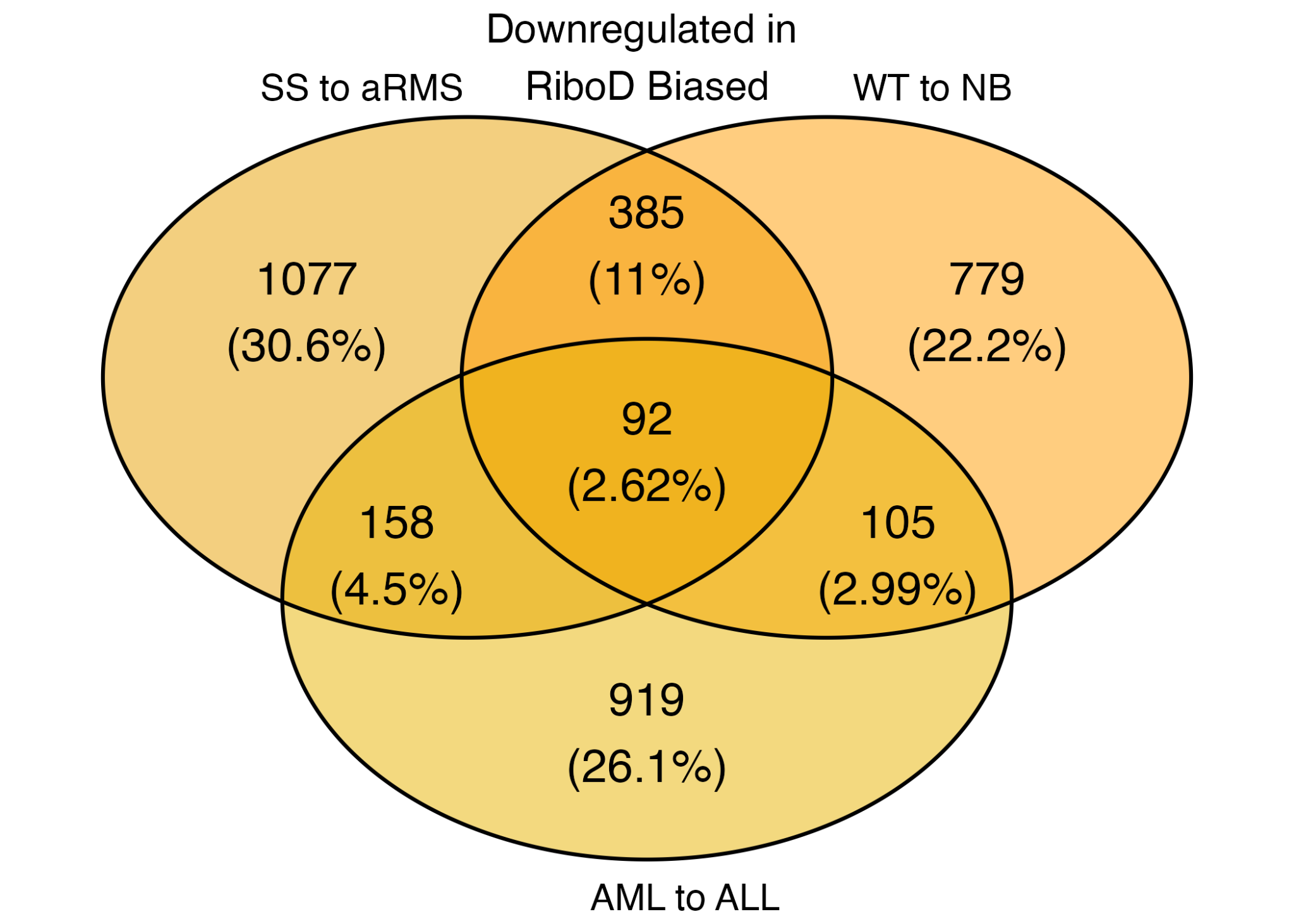

**Fig S17**: Venn diagram of genes commonly upregulated between SS RiboD relative to aRMS PolyA, WT RiboD relative to NB PolyA, and AML RiboD relative to ALL PolyA.
