## Supplemental Figure 16 for "Assessing the influence of transcript enrichment methods on RNA-sequencing expression profiles"

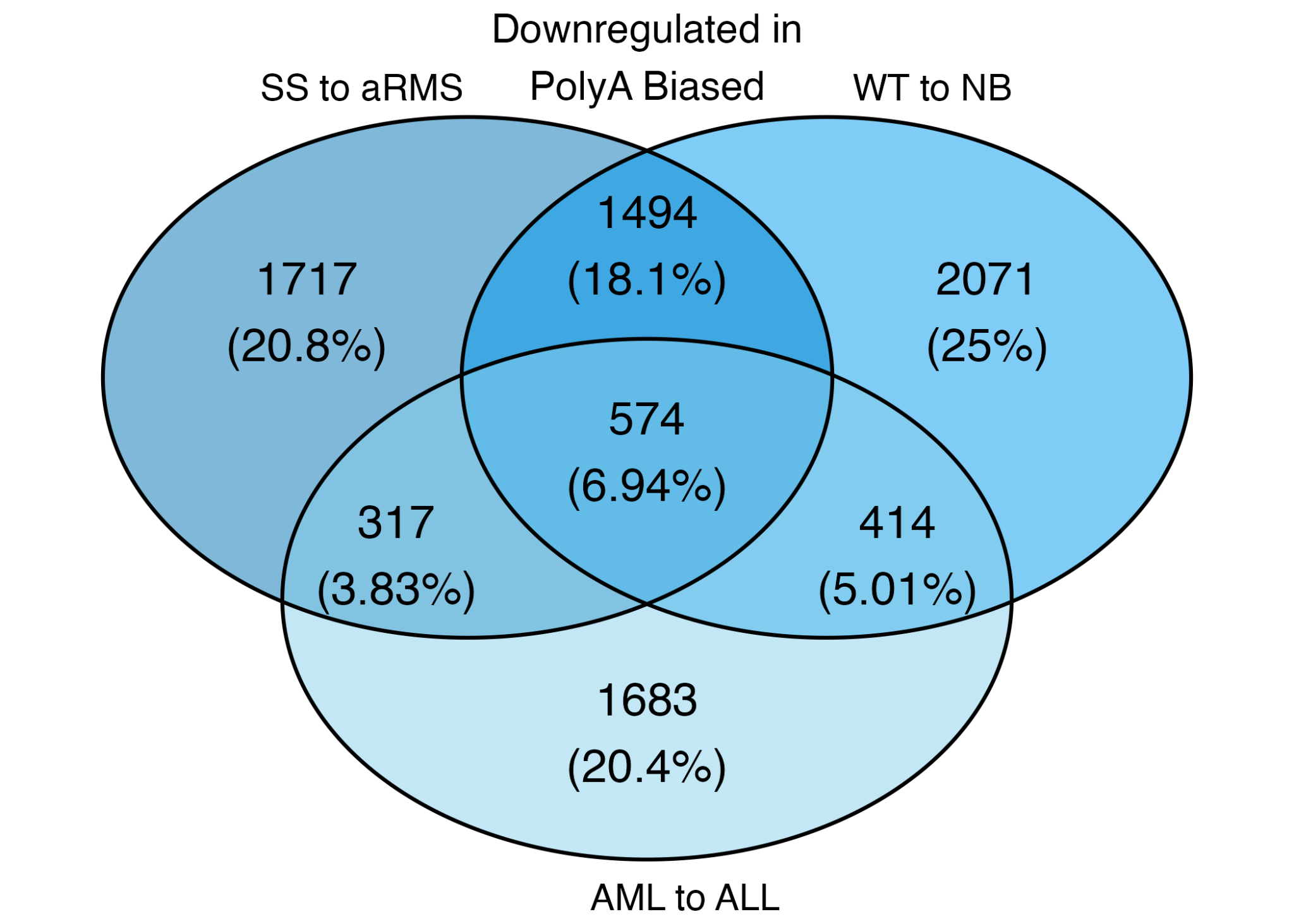

**Fig S16**: Venn diagram of genes commonly downregulated between SS PolyA relative to aRMS RiboD, WT PolyA relative to NB RiboD, and AML PolyA relative to ALL RiboD.
