## Supplemental Figure 15 for "Assessing the influence of transcript enrichment methods on RNA-sequencing expression profiles"

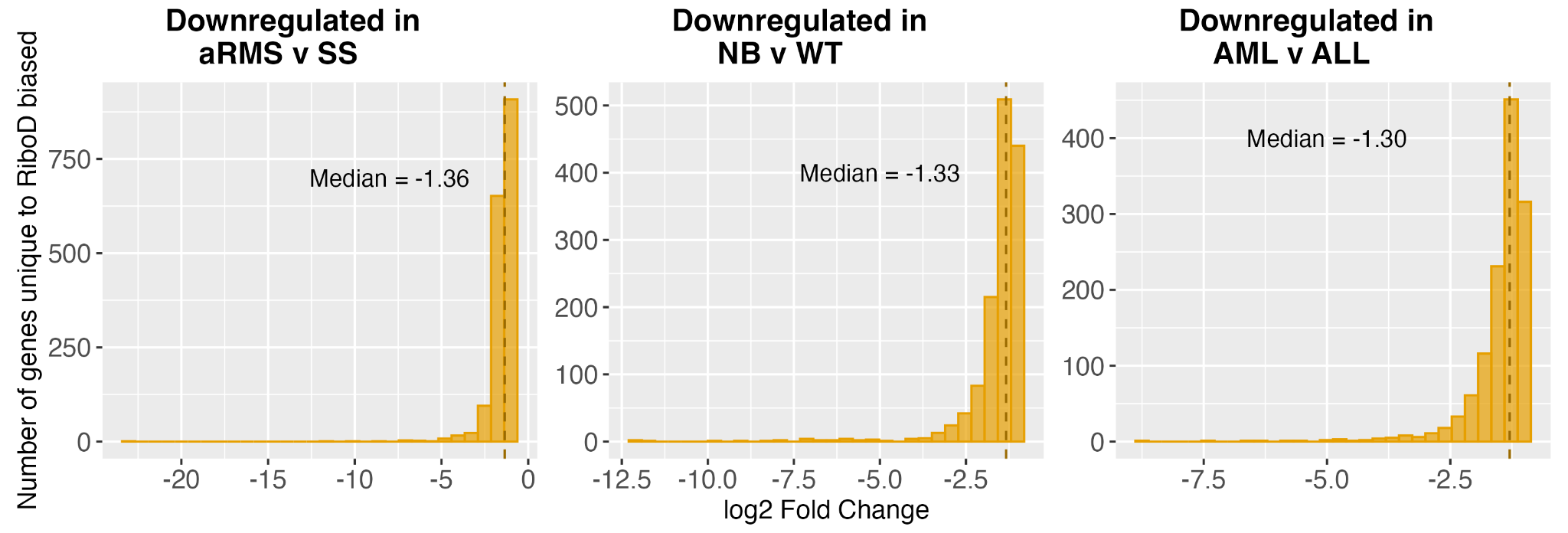

**Fig S15**: Histogram showing log_2_ fold change values of genes uniquely downregulated in RiboD relative to PolyA across disease comparisons.
