## Supplemental Figure 14 for "Assessing the influence of transcript enrichment methods on RNA-sequencing expression profiles"

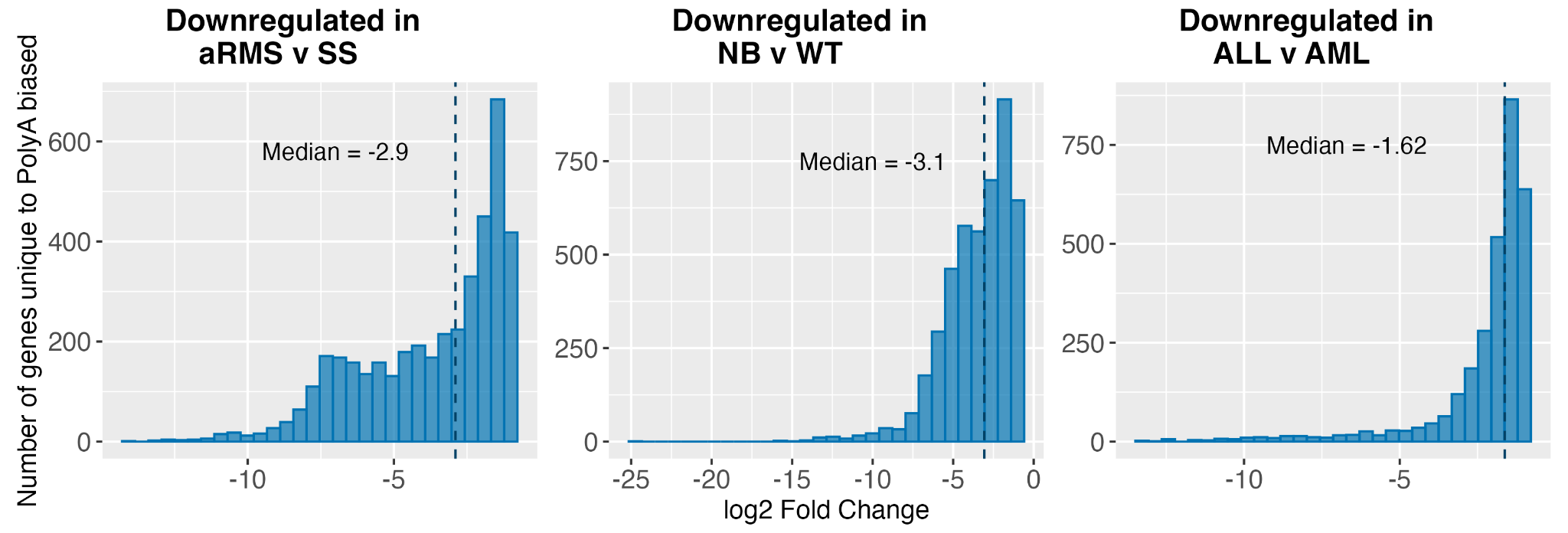

**Fig S14**: Histogram showing log_2_ fold change values of genes uniquely downregulated in PolyA relative to RiboD across disease comparisons.
