## Supplemental Figure 11 for "Assessing the influence of transcript enrichment methods on RNA-sequencing expression profiles"

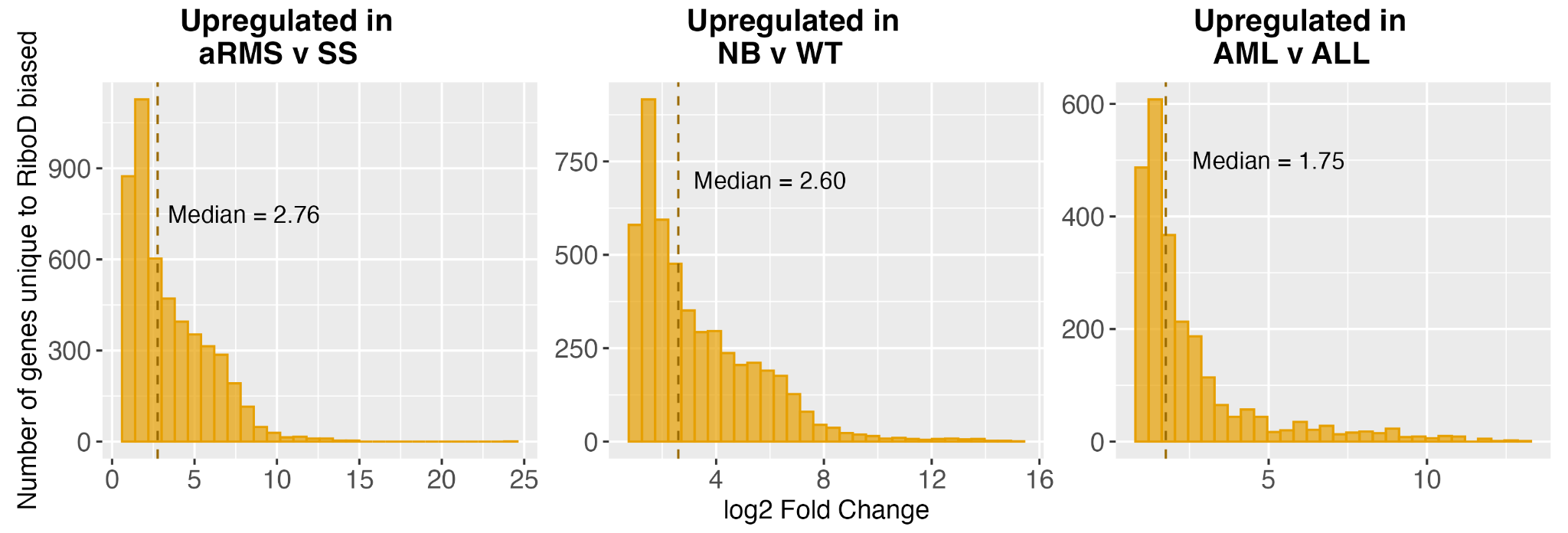

**Fig S11**: Histogram showing log_2_ fold change values of genes uniquely upregulated in RiboD relative to PolyA across disease comparisons.
