## Supplemental Figure 10 for "Assessing the influence of transcript enrichment methods on RNA-sequencing expression profiles"

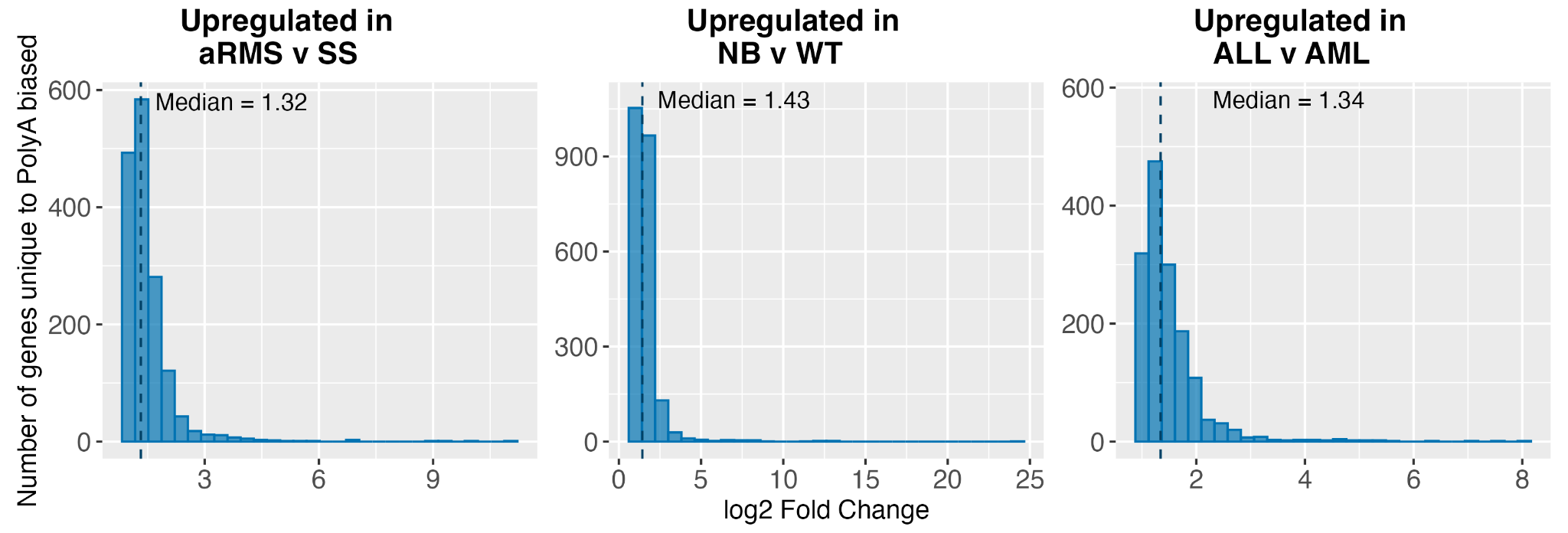

**Fig S10**: Histogram showing log2 fold change values of genes uniquely upregulated in PolyA relative to RiboD across disease comparisons.
