## Supplemental Figure 9 for "Assessing the influence of transcript enrichment methods on RNA-sequencing expression profiles"

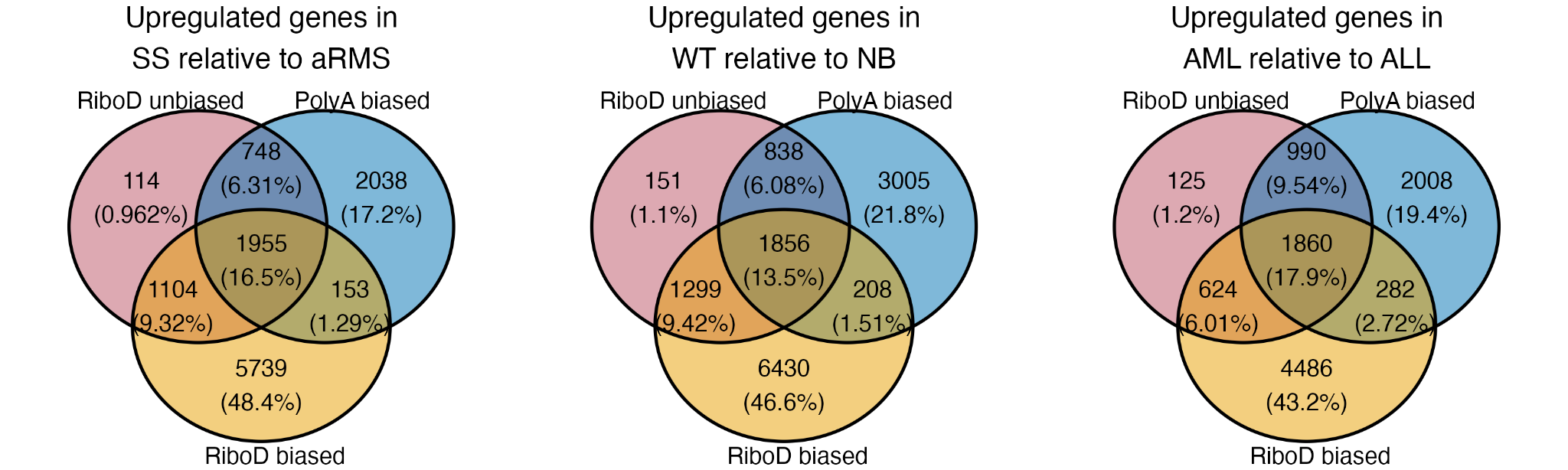

**Fig S9**: Venn diagram of genes found to be upregulated in RiboD unbiased, PolyA biased, and RiboD biased across disease comparisons.
