## Supplemental Figure 8 for "Assessing the influence of transcript enrichment methods on RNA-sequencing expression profiles"

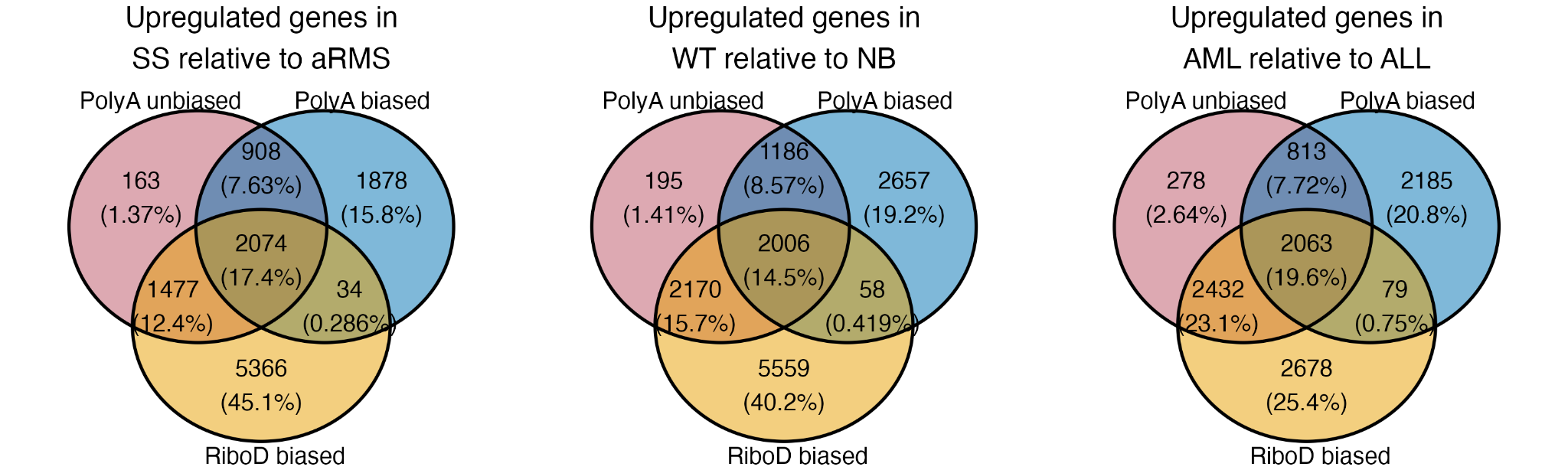

**Fig S8**: Venn diagram of genes found to be upregulated in PolyA unbiased, PolyA biased, and RiboD biased across disease comparisons.
