## Supplementary figures and images for "Assessing the influence of transcript enrichment methods on RNA-sequencing expression profiles"

### Supplemental Figure 3

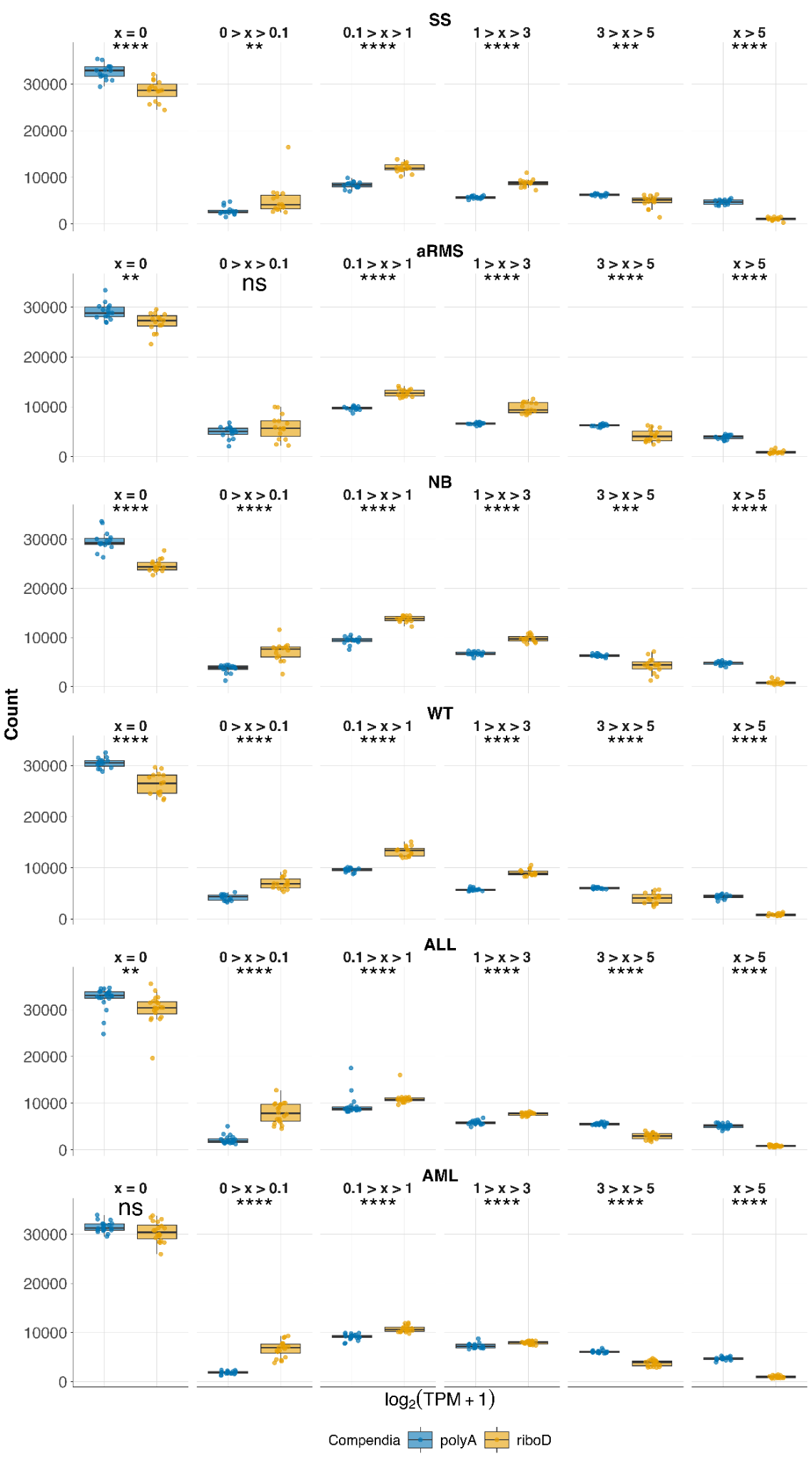

**Fig S3.** Boxplot showing the number of unique genes measured at increasing log_2_(TPM+1) levels.

### Supplemental Figure 5

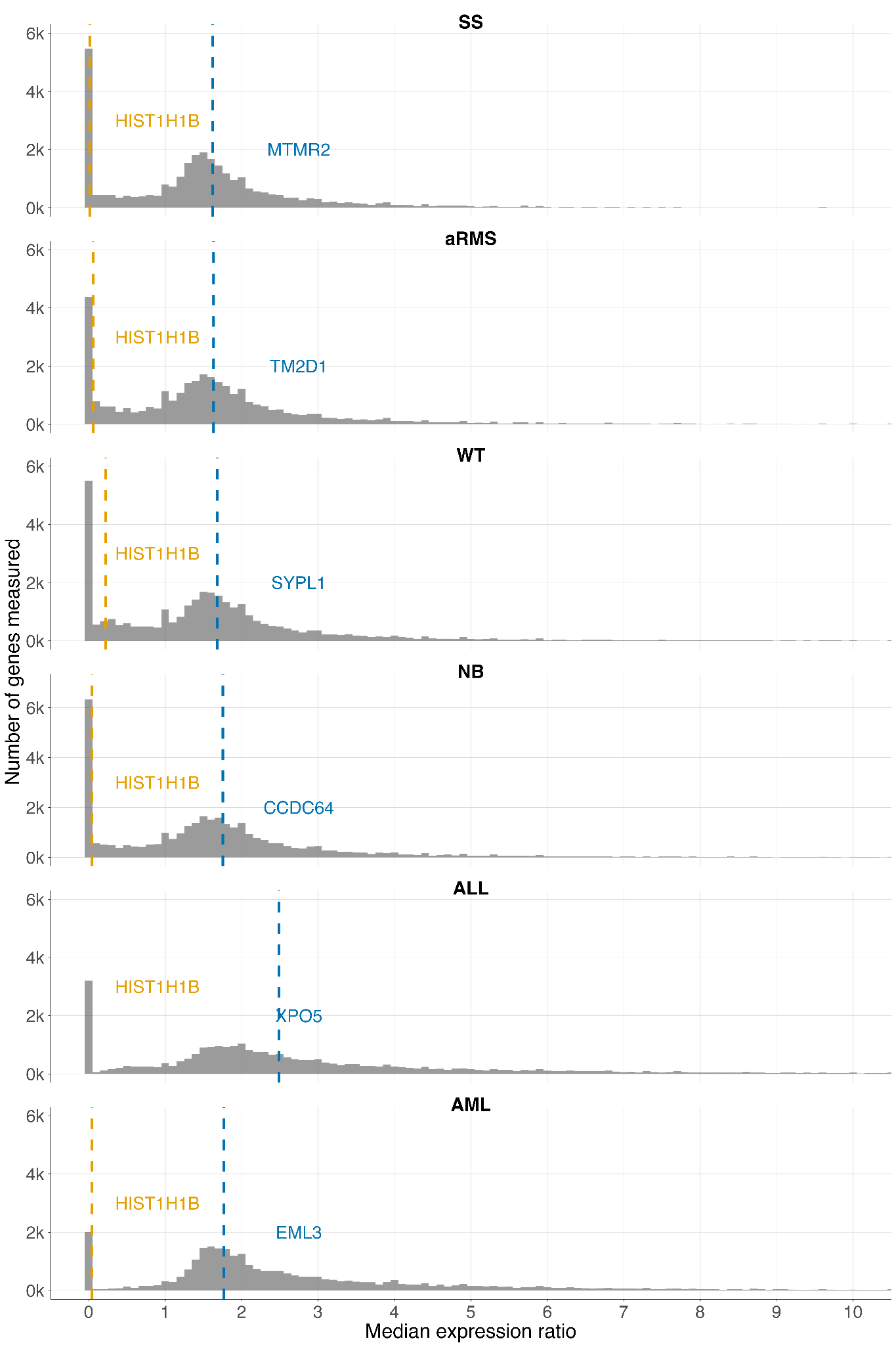

**Fig S5.** Histogram of median ratio distributions.

### Supplemental Figure 6

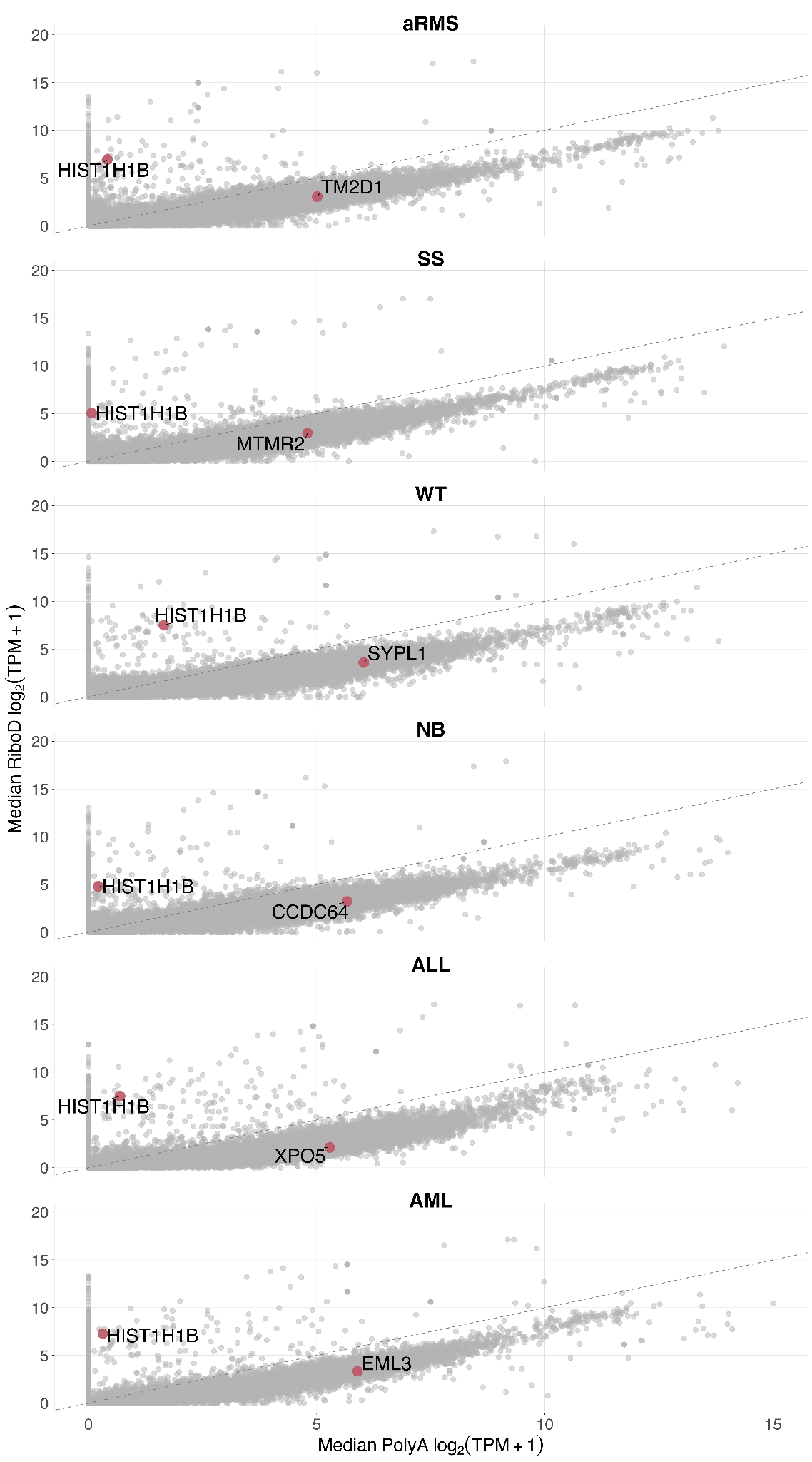

**Fig S6.** Median expression per gene.

### Supplemental Figure 7

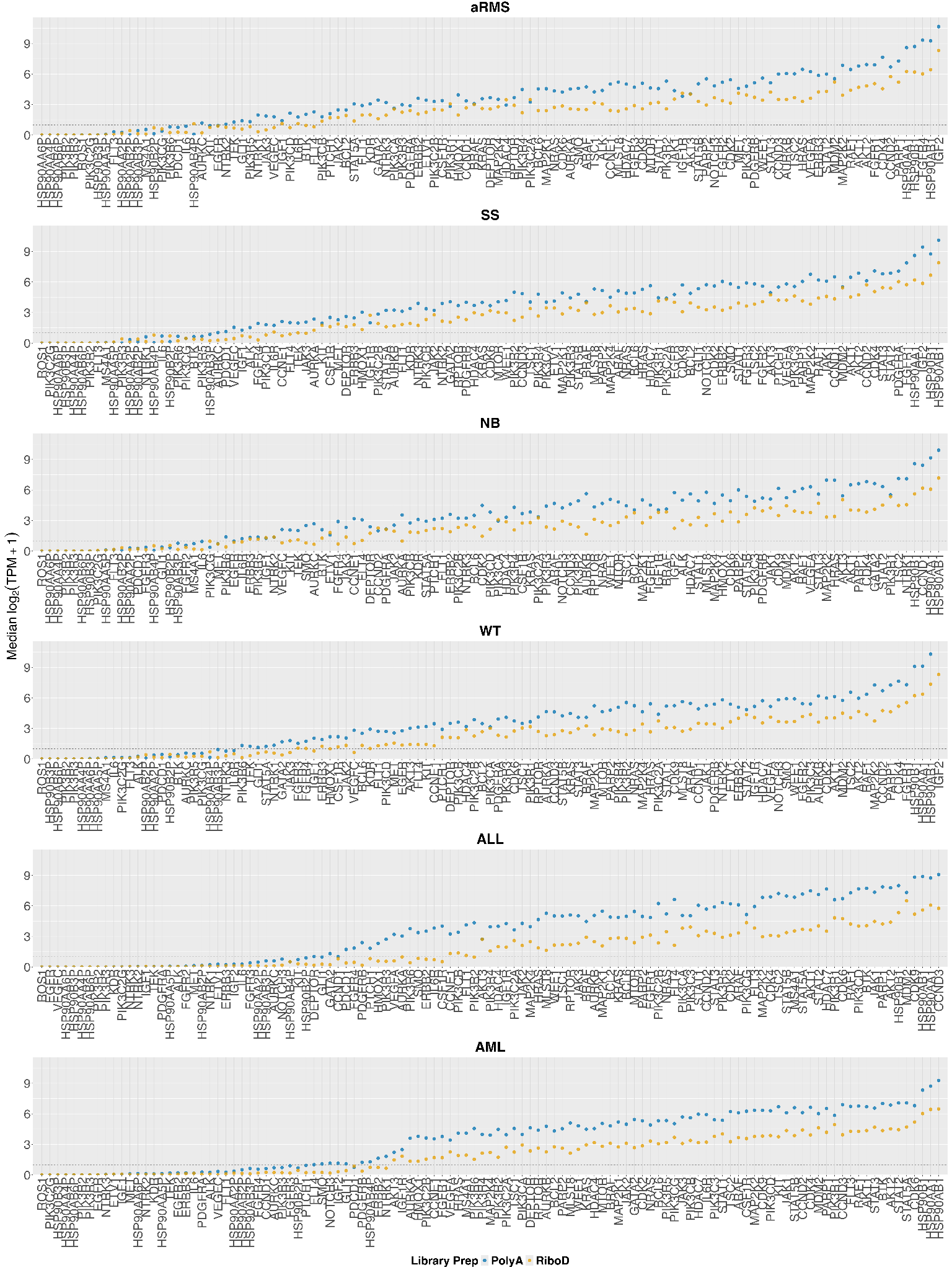

**Fig S7.** Median expression of selected druggable genes.
