## Supplemental Figure 4 for "Assessing the influence of transcript enrichment methods on RNA-sequencing expression profiles"

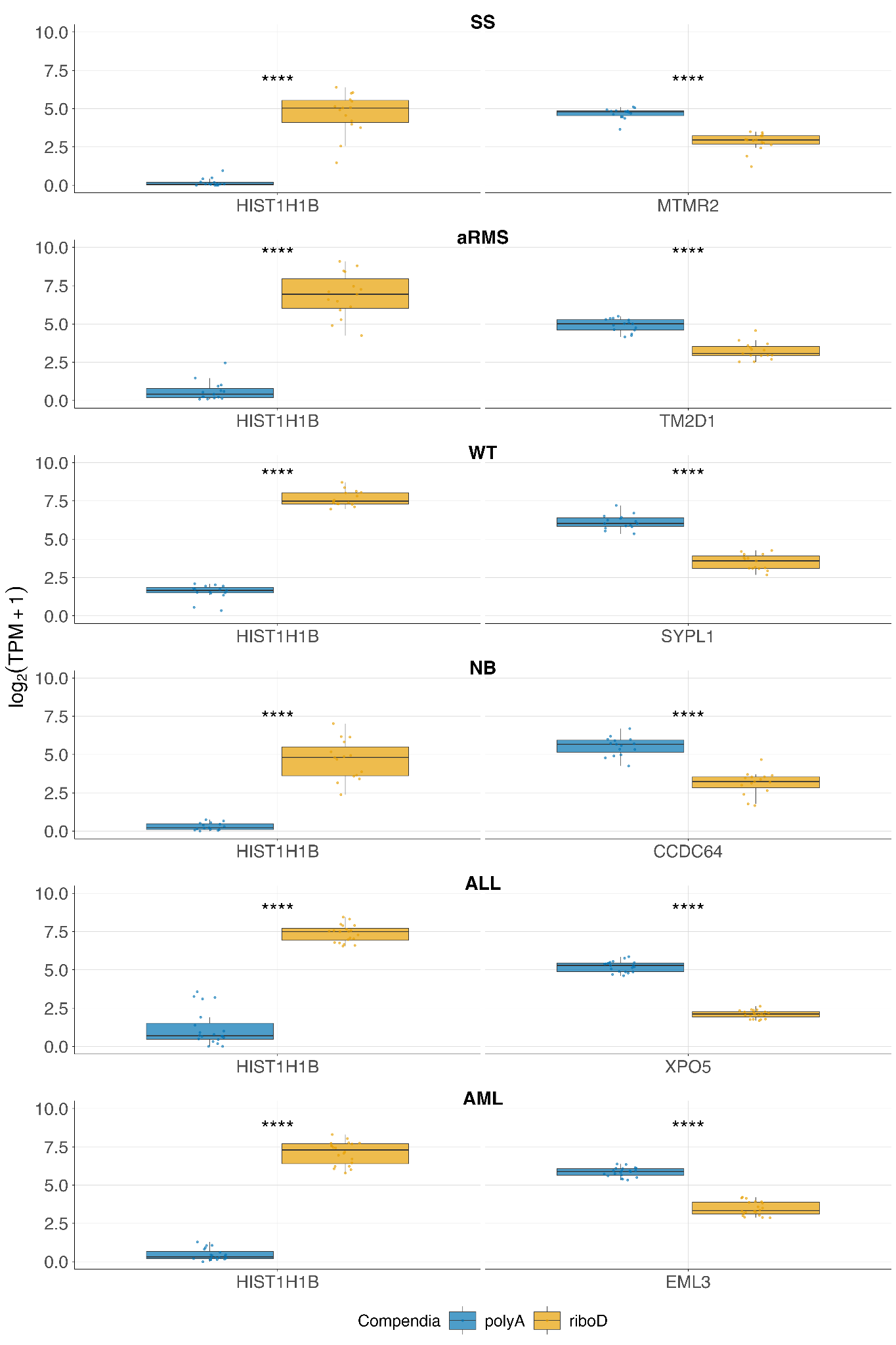

**Fig S4**. Boxplot showing expression level of HIST1H1B, a nonpolyadenylated histone subunit gene, and average median ratio gene, calculated as the median expression level in PolyA samples divided by the median expression level in RiboD samples.
