## Supplemental Figure 2 for "Assessing the influence of transcript enrichment methods on RNA-sequencing expression profiles"

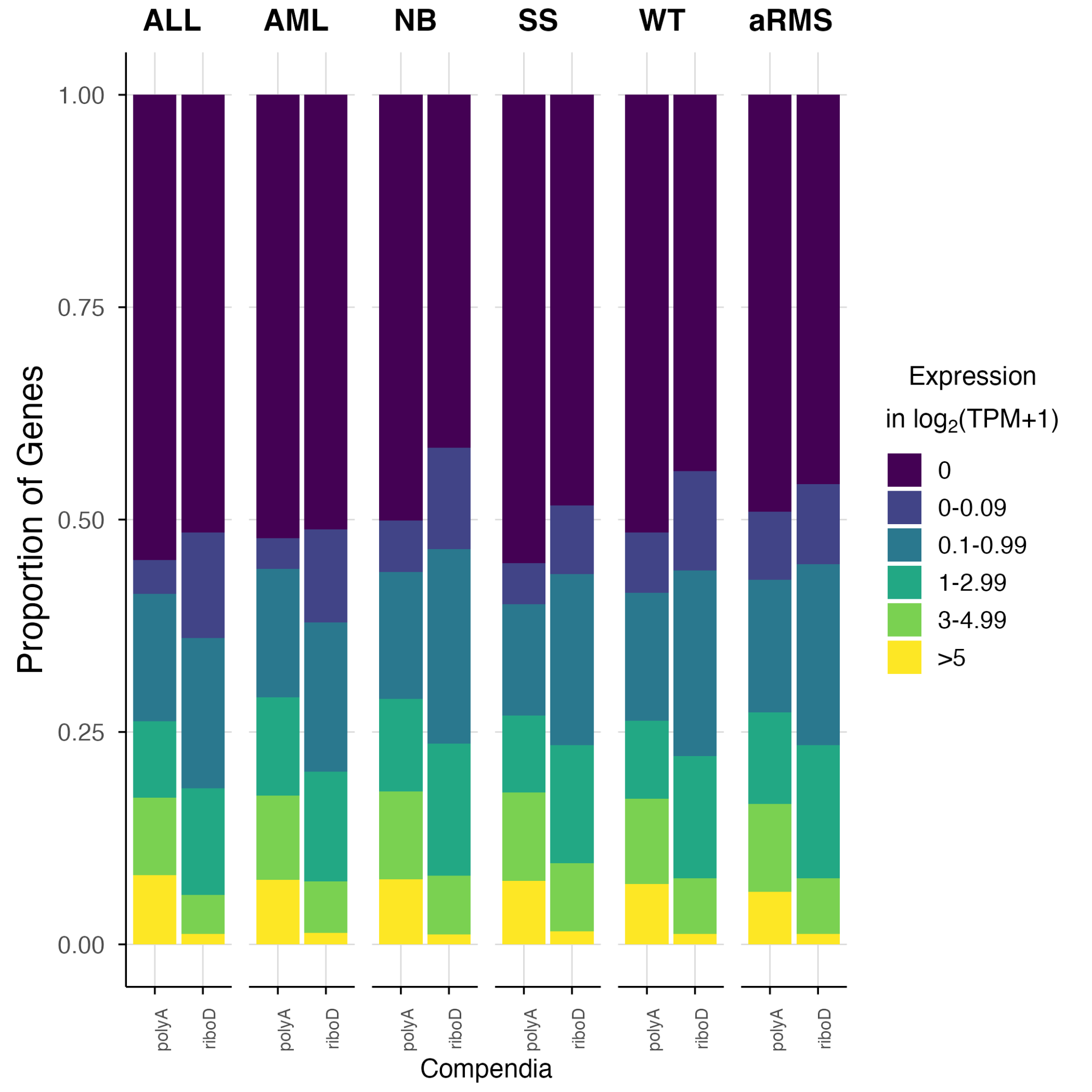

**Fig S2.** Stacked bar chart showing the proportion of unique genes measured at different log_2_(TPM+1) levels.
