## Supplemental Figure 1 for "Assessing the influence of transcript enrichment methods on RNA-sequencing expression profiles"

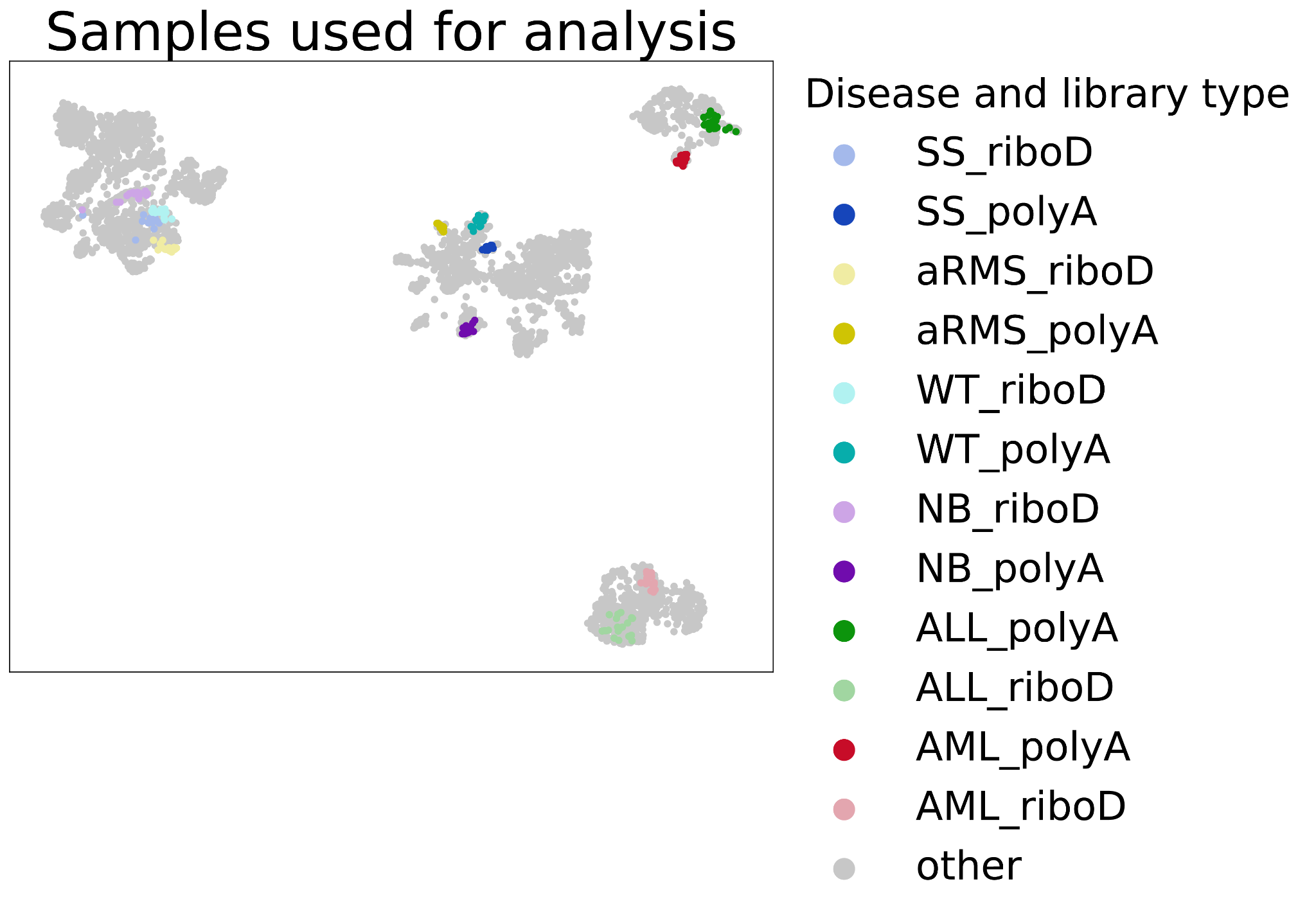

**Figure S1.** Samples used for analysis. UMAP of sample number-matched PolyA and RiboD compendia labeled by samples used in statistical and comparative analysis. For SS, aRMS, WT, and NB, n=15 for PolyA and n=15 for RiboD. For ALL and AML, n=20 for PolyA and n=20 for RiboD.
